# nCORE: Cycle-aware visualization of mechanistic pathways in closed and open networks

**DOI:** 10.64898/2026.12.12.773567

**Authors:** Tyler G. Southam, Joe Breslin, Jessica M. J. Swanson

**Affiliations:** Department of Chemistry, University of Utah, 315 S 1400 E, Salt Lake City, UT 84112-0850, USA

**Keywords:** Mechanistic Pathways, Cycles, Directed Network Graphs, Network Visualization, Markov State Models, Kinetic Models, Flux Decomposition

## Abstract

Many biological processes proceed through competing mechanistic pathways connecting intermediate states. In closed networks, pathways that return a system to an initial state, such as for a catalyst, molecular motor, or transport protein, are naturally represented as cycles. In open networks, pathways connect defined source and sink states, but often also include interconnected cycles that collectively shape the network response. Existing network visualization tools generally organize networks based on nodes and edges, making it difficult to preserve, compare, and interrogate entire pathways and their associated properties. In this article, we present network Cycle-Oriented Relational Explorer (nCORE), a cycle-aware visualization application designed to identify, compare, and communicate mechanistic pathways in complex, open and closed networks. nCORE is built on the flexible and efficient graph-tool Python library and employs a polygon-based layout algorithm that places the most important cycles in the center of the network and organizes interconnected pathways around them, providing an intuitive, hierarchical final architecture. User-defined source and sink states extend this pathway-oriented representation to open networks, while retaining the cycle-specific attributes, directional edges, and overlapping pathways central to uncovering cyclic mechanisms. Advanced filtering controls and dynamic data handling further facilitate network analysis, exploration, and comparison, reducing friction between data generation, mechanistic interpretation, and graphical visualization.

## 1. Motivation and significance

Biomolecular processes frequently proceed through multiple sequences of interconnected intermediate states. These mechanistic pathways can be represented in a graph network as a series of states, represented as nodes (equivalently called vertices), with transitions between states represented as edges. Properties associated with transitions, such as fluxes or transition rates, quantify the kinetic behavior of the system and describe how flow is distributed across competing pathways. Some mechanisms are naturally cyclic: for example, enzymes, motor proteins, and transporters return to their initial states after completing a functional event. Other mechanisms are open, connecting defined source and sink states, such as in the conversion of reactants to products or the metabolism of nutrients. The example process used herein is the transport of potassium ions through model ion channels. These channels are modeled by intermediate states with either four or six binding sites that can be occupied or unoccupied by potassium ions, yielding 2^4^ = 16 and 2^6^ = 64 possible states, respectively. Potassium ions are transported through competing sequences of transitions while the channel returns to its initial state. Each completed cycle therefore represents a distinct mechanistic pathway for ion transport.

Identifying these pathways is only the first step: a network representation shows which transitions are possible, whereas flux through those transitions reveals the dynamics of the system. Notably, the forward (F) and reverse (R) directions both carry information that is lost when just the net (N) effects are considered. For example, a net flow of 5 could refer to a forward flow of 10 and a reverse flow of 5 or, just as likely, refer to a forward flow of 10,000,000 and a reverse of 9,999,995. While these two scenarios both have the same net difference, they represent drastically different dynamics. Similarly, when transitions involved in multiple cycles are defined by a single edge-level flow it is not possible to resolve how much of that flow should be attributed to each cycle. To alleviate this, cycle decomposition provides a means for obtaining these individual cyclic pathways, while flow decomposition further quantifies how much each edge contributes to the cycles it is involved in, clarifying how competing paths contribute to the total flow through the network[10]. Together, directional flow and cycle-resolved pathway analysis reveal which mechanisms dominate, which transitions they share, and how competition among mechanisms changes under different conditions. However, extracting this mechanistic insight from increasingly large and interconnected networks requires visualization tools that preserve the identity, directionality, attributes, and shared transitions of competing pathways.

The current landscape of network visualization software generally consists of complete programs and libraries. Programs, like Gephi[1] or Graphviz[2], offer command-line control and custom scripting that allow for the quick generation and visualization of network graphs. These programs also offer directed edges, dynamic visualization, and node/edge customization. The primary barrier for these programs, however, is the extent to which they’ve been generalized. This results in the end-user needing to do much of the heavy lifting if their use case deviates from the typical network. For instance, Graphviz can generate network visuals through descriptive command line prompting but adapting it into an interactive environment for dynamic filtering and exploration would require substantial development. Similarly, Gephi is built around nodes and edges being the primary input that comprises a network. It does not natively treat a complete cycle or source-to-sink route as a coherent mechanistic pathway with its own identity and attributes. Supporting this functionality would require a custom, pathway-aware data model; logic that preserves intersecting cycles and open routes; pathway-aware filtering and attributes; and a user interface for visualizing competing mechanisms. Developing these features would be equivalent to the work required to create a new program while still under the constraints of Gephi’s architecture.

CycleViz[5] is one of the few visualizers built explicitly around cyclic paths. CycleViz was developed for the interpretation of genomic data and consequently represents cycles fitting to that domain. This primarily consists of circular, circos-style visualizations paired with biologically annotated data. While this representation is effective for its application, it does not provide a domain-independent framework for general, user-defined cycles as the input object because domain-specific assumptions are embedded into both its input structure and visual representation. Furthermore, CycleViz depicts one cycle at a time rather than embedding cycles into a larger network, preventing the visualization of uniquely defined cycles and the nature of their intersection. Alternatively, when complete projects like Gephi and Graphviz are not suited for a user’s needs, several libraries exist to provide a foundation for custom development. The most used are NetworkX[3] and graph-tool[4].

Herein we present nCORE, a pathway-oriented interface for interactively creating network visualizations that clearly distinguish interconnected cycles and source-to-sink pathways. Its cycle-specific functionality remains central: the initial layout preserves cyclic organization, cycle-level attributes remain associated with complete mechanisms, and intersecting cycles can be colored, filtered, and compared without collapsing into undifferentiated edge flow. The same framework can also represent open networks by designating source and sink states, allowing mechanistic routes that do not return to their starting state to be visualized and analyzed. This is accomplished through several distinct design choices. First, the cycle-based initial layout algorithm places nodes such that the network’s cyclic structure is immediately visible. Second, filtering tools reduce the network to the pathways relevant to a particular question while retaining their defining transitions and attributes. Finally, a distinct coloring scheme of maximally distinguishable colors[9] is paired with edge weightings and line appearance patterns to distinguish and compare cycles and edges. To accomplish these design choices and maintain accessibility by other domains, graph-tool was chosen as the underlying performance library for its inherent Cairo/GTK GUI environment, C/C++ backend, Python integration, and built-in scalable force-directed placement (SFDP) algorithms. This allows for efficient loading, customization, and navigation of complex networks [6-8] while adaptable input formatting supports both domain-specific cyclic mechanisms and open source-to-sink processes.

Using this software involves loading CSV files containing the cycle decomposition for the chosen system. These CSV files can be augmented with any number and type of user-defined attributes for each cycle, edge, and node, such as net flow through each cycle, rates or fluxes on each edge, and/or state populations for each node. The user can then filter the view to the desired cycles, edges, or nodes; adjust the edge coloring and the layout of nodes; and save an image of the current view. Multiple loaded networks can be switched between and filtered individually. The adjusted network layout, filtering, and resolved attributes can be saved and later reloaded so work can progress through multiple interactive sessions. Additionally, to aid in comparison between networks, node positions from one graph can be retained when loading subsequent graphs. This flexibility allows the user to, for example, visually compare the relative contribution of different cycles under different nonequilibrium conditions, such as two different voltages or reactant concentrations. Thus, with minimal adjustments, nCORE enables direct comparison between networks and the production of images that convey changes in the relative flow through competing pathways under different conditions. This reduces the time spent manually producing figures and enables the visualization of larger systems that were previously not tractable by hand. Our motivation in developing nCORE was the need to explore, compare, and visualize biomolecular mechanisms involving cycles. The results from early prototypes of this software can be seen in a previously published paper[11] for these purposes and will play a central role in upcoming publications.

## 2. Software description

nCORE is a Python-based graph network visualization tool that utilizes a cycle-first node layout algorithm. The controls aim to facilitate the analysis, comparison, and communication of competing mechanistic pathways while preserving the cyclic organization through which those pathways are represented.

### 2.1. Software architecture

nCORE is a Python application organized according to a model-view-controller architecture with each component implemented as its own class (**Figure 1**). The main.py script initializes an instance of each class and establishes the references between them. nCORE relies on the graph-tool library[4] for graph object creation, manipulation, and visualization. User control is accepted via the GTK3 GUI in the view class which passes any data-related commands to the controller, ultimately passing them to the model. The model class handles file I/O, constructing graph objects, and maintaining associated user-defined attributes from imported network information. User-defined filtering criteria are evaluated against the underlying graph properties to generate Boolean masks, allowing the displayed network to be modified without altering the original graph structure. User-defined filtering requests are relayed from the view through the controller to the model which generates the corresponding masks. The controller then combines these masks and applies them to the graph view.

**Figure 1:**
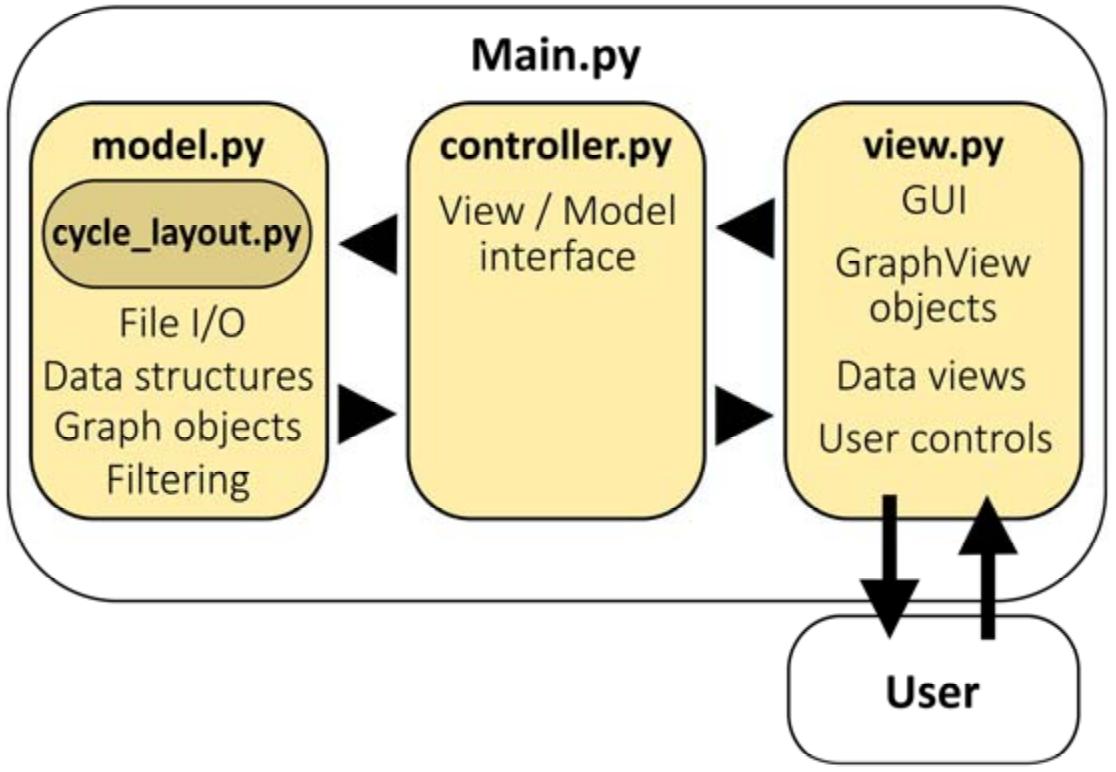
Schematic of nCORE’s model-view-controller architecture. Each module is shown with their primary responsibilities and communication pathways between them.

### 2.2. Software functionalities

#### 2.2.1 File I/O

nCORE reads comma-separated values (CSV) files in which each row represents a pathway through the network, defined by an ordered sequence of nodes and an associated flux value. Additional columns can specify pathway-, edge-, or node-level attributes, allowing the input format to accommodate networks with varying topologies and associated properties. nCORE also enables users to visualize networks using any set of node images. The current view of a network can be saved and reloaded as a graph-tool binary (.gt file extension) recreating all user-defined properties, node images, and node placement. When loading subsequent graphs with identical nodes, the positions of the currently loaded graph can be applied to the new graph as it’s loaded. Finally, one can save images of the current graph-view as any of the supported file types (.PNG, .JPG, .SVG).

#### 2.2.2 Pathway Representations in Open and Closed Networks

As a fundamental feature, nCORE maintains complete pathways as identifiable objects. In closed networks, a pathway is represented as a cycle that returns to its initial state; in open networks, designated source and sinks states define the pathways endpoints. Both representations can carry pathway-specific attributes and use the same coloring, directional display, filtering, layout, and data-table functions. nCORE also supports hybrid network representations, in which source-to-sink pathways coexist with cycles connecting intermediates (**Figure 2**). This design broadens the range of mechanisms that can be analyzed while preserving the specialized cycle-level resolution for systems whose function is inherently cyclic.

**Figure 2:**
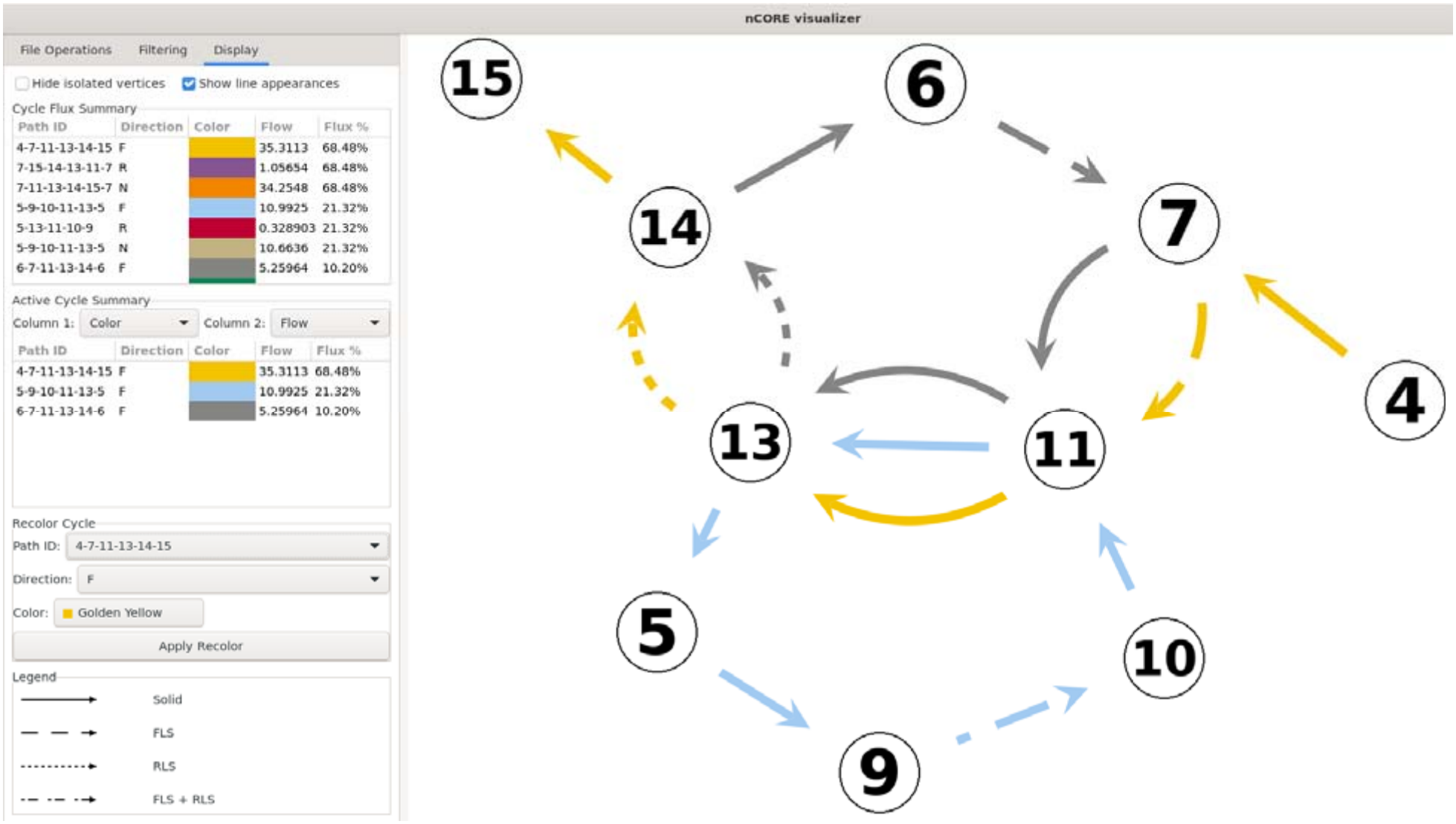
Display tab for an open graph network. The display tab holds dynamic data tables, color selection controls, and the edge line legend. The network shows a yellow, source-to-sink path with cyclic pathways diverging from its intermediates.

#### 2.2.3 Initial cycle layout

Given the goal of comparing the relative importance of competing pathways in a network, we developed a cycle-focused initial layout algorithm. This algorithm is implemented in the cycle_layout.py script and begins with defining a concentric ring grid with equidistant predefined points for candidate node placement. The first cycle in the input file is placed at the center of the network by defining a polygon connecting its nodes (**Figure 3b**) on a ring with a sufficient number of candidate sites. In the case of subsequent cycles with a single node already placed, a new center is selected on a larger concentric ring and the remaining nodes are placed around that center on available concentric ring placement points. When more than one node has already been placed, the algorithm identifies the longest unplaced segment (e.g., **HGF** in **Figure 3c**. which will connect to anchor nodes **B** and **C**). Next, it must decide whether to place that segment above or below the line connecting the two anchor nodes, effectively placing the new cycle toward the inside or outside of the already placed cycle. An exponential distance decay function *f*(*d*) = *e*^−*d*/*α*^ employing a user defined distance scale parameter *α* (default set to 2 μm consistent with the spacing between concentric rings) is used to evaluate the sparsity of the local environment above and below the defined line. The side with a lower node occupancy is chosen for placement (**Figure 3d)**. Node positions are then chosen to minimize the total path length of the segment before moving on to the next segment or cycle placement.

**Figure 3:**
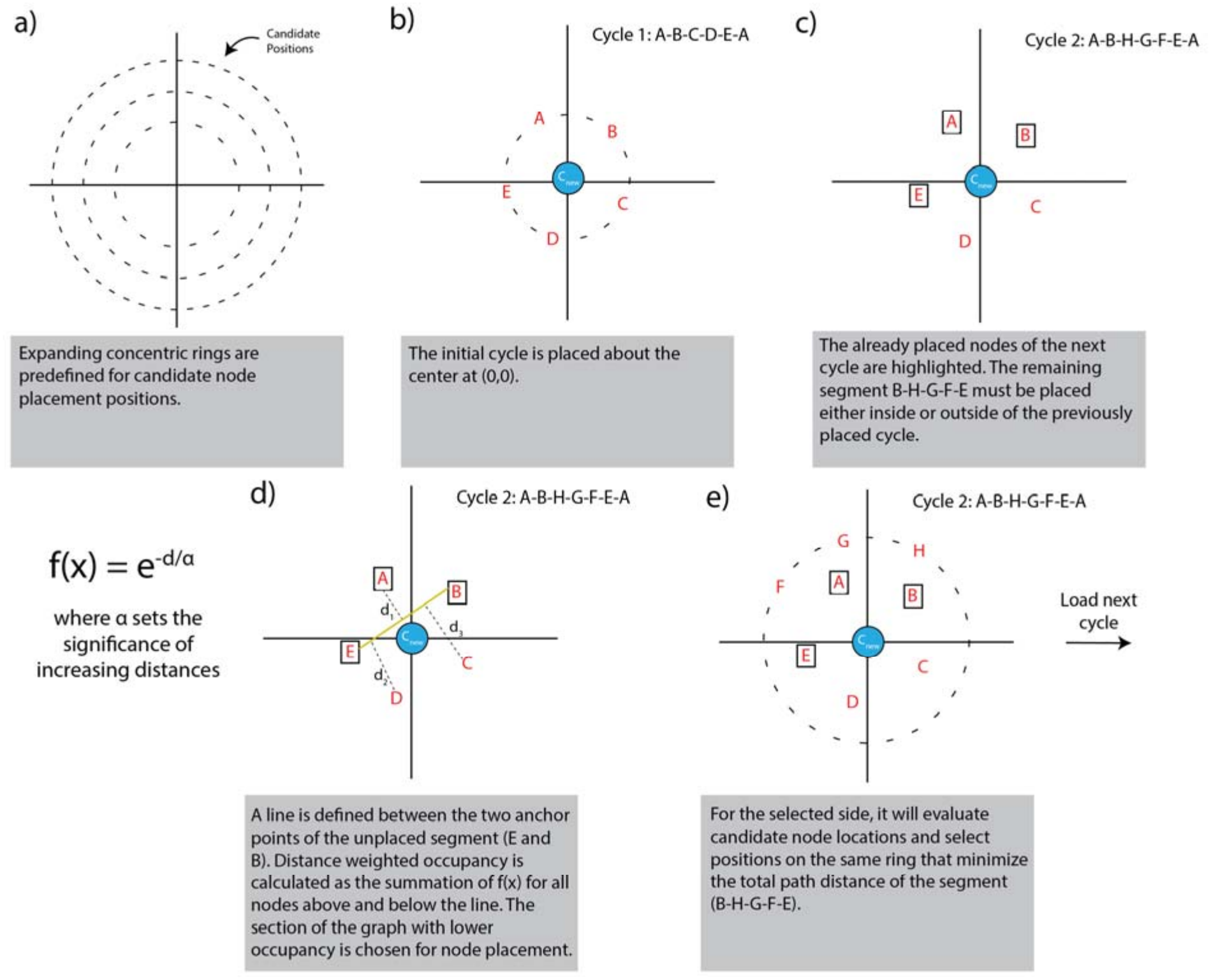
The cycle layout algorithm. a) A predefined grid of expanding concentric rings with equidistant spacing is defined. b) The nodes of the first cycle are placed equidistantly about the origin. c) The already placed nodes of the new cycle are located and the longest unplaced segment is defined (including the anchor points of that segment, B and E in this case). d) For a given segment, a line between the anchor points is defined and each side of the line is evaluated as the summation of f(x) for all nodes on that side. The side with the lower score is then used for placement evaluation. e) Candidate node positions are chosen as the positions that minimize the path length of the unplaced segment before evaluating the next segment or cycle.

Once all cycles have been initially placed (via graph object initialization within model.py), an SFDP algorithm is run, holding the first cycle’s nodes static, to reduce any remaining unnecessary edge crossings. SFDP is a scalable force-directed placement algorithm that works by creating a series of increasingly coarse-grain representations and iteratively finding each representation’s equilibrium position. Equilibrium positions are obtained by allowing connected neighbours to feel a spring force with some set equilibrium distance while a global repulsive force acts on all nodes. Other conventional force-directed algorithms, namely Fruchterman-Reingold (FR), use the same spring-based forces but simply act on the entire graph at once. Algorithms like FR have been shown to get trapped in local minima while SFDP, more consistently, escapes them. This seemingly simple algorithm produces surprisingly effective layouts that have distinguishable cycles even for larger datasets.

#### 2.2.4 Conditional Filtering

As network complexity increases, visual interpretation becomes more challenging. For example, in networks with relative weights for the flux through edges and/or cyclic pathways, the number of non-productive and low-flow pathways increases dramatically with network size. Without efficient filtering controls, these pathways can clutter the cycles of interest and hinder the usability of the program. We have implemented conditional filtering that is built on the user-defined attributes provided in the CSV file. Any of these attributes can be used to filter the current graph down to the paths of interest. In the current release, ‘AND’, ‘OR’, and ‘NOT’ filtering has been implemented to provide users with complete control over the set of filters they wish to access. These can be used such that top-down reading of the filter list describes the filter groups and order of application. Allowing users full control over flexible filter sets is intended to generalize the program so users outside of the typical use case can quickly create the filters needed to visualize the important aspects of their system.

#### 2.2.5 Dynamic Data Tables and Cycle-Driven Colouring

To aid quantitative analysis, dynamic data tables were implemented (**Figure 2**). The first data table shows all cycles from the loaded file with their direction, the applied color, the flux magnitude, and the flux%. A second data table shows data for only the currently visible cycles with two user-adjustable columns of data that can show any of the loaded attributes. With this information available, users may want to recolor a given cycle to highlight patterns within their data. This can be done via the ‘Recolor Cycles’ column which allows users to select a cycle and its direction from their current filtered view and apply a new color. To aid in the efficacy of our program as a visualizer, we used a palette of 20 maximally distinct colors for the most discernibility between cycles.

## 3. Illustrative examples

### 3.1 Visualization of cycle-decompositions of K^+^ ion channels

nCORE was originally built to aid in the analysis and visualization of competing ion-transport mechanisms, represented as cycles through the channel’s intermediate state network. To demonstrate nCORE’s usefulness, we loaded a cycle decomposition of a 4-site (16-node) and a 6-site (64-node) network representing model K^+^ ion channels. Because of the program’s cycle-oriented nature, these cycles can be paired with associated user-defined attributes -- the % flux of a given pathway, the populations of each state, the flux- and rate-limiting-steps, as well as the net direction for each given cycle. Upon loading each network, the initial layout algorithm is applied, and a forward direction filter is set, creating a clean workspace and visually preserving the network’s cyclic nature. To examine the effectiveness of the initial layout algorithm, we compare those generated by our algorithm paired with an SFDP algorithm, a Fruchterman-Reingold algorithm, and an SFDP algorithm [12] (**Figure 4**). Our algorithm with SFDP provides the cleanest workspace with minimal crossings and optimal node placement in both the 4- and 6-site examples. Furthermore, as the system size increases, typical placement algorithms tend to excessively cluster the nodes due to the highly interconnected nature of our biological processes of interest. This behavior becomes apparent in the 6-site example where our algorithm is the only one capable of maintaining consistent spacing between nodes and preserving the cyclic nature of the network.

**Figure 4:**
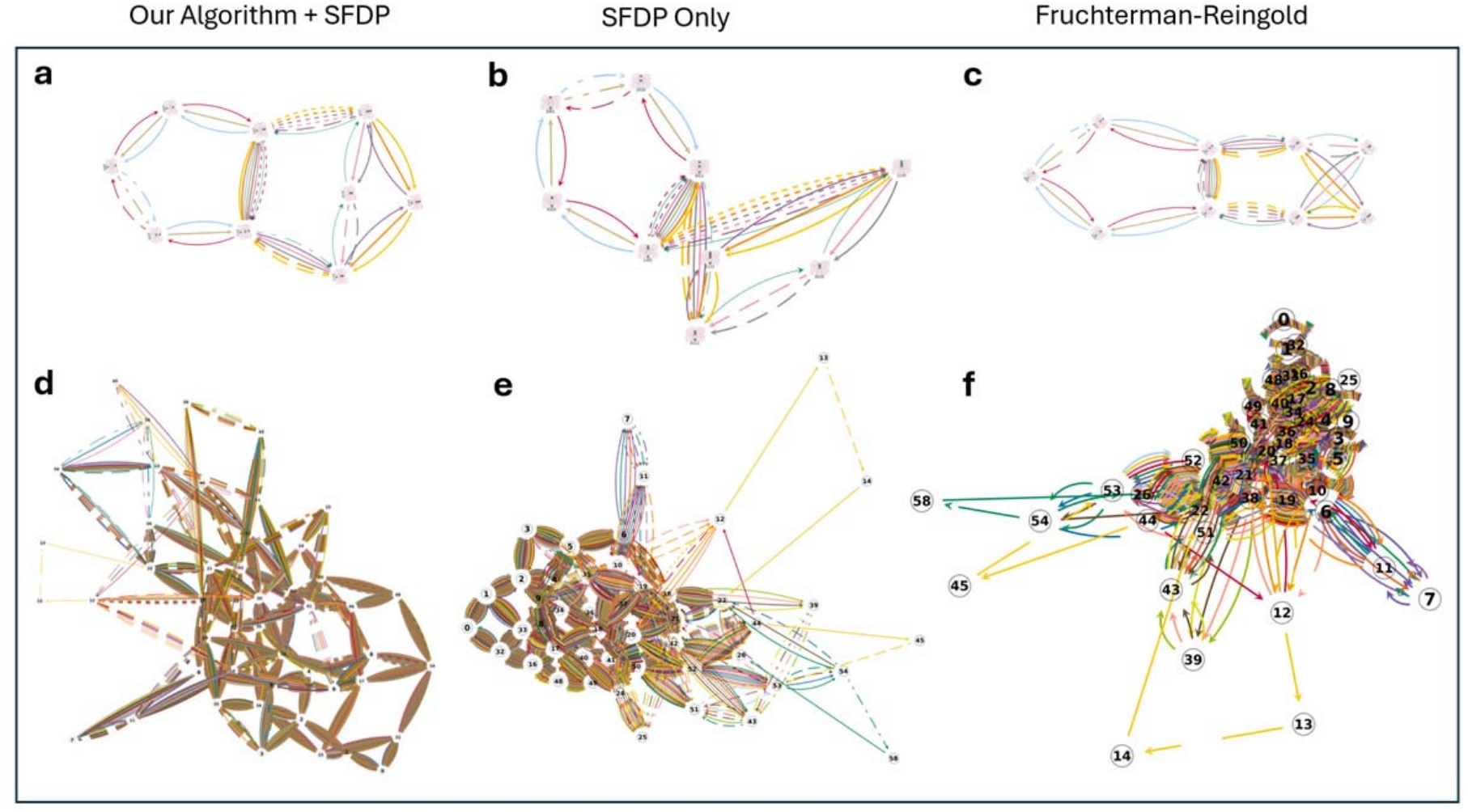
Different initial layout algorithms. For the 4-site K+ ion channel model: (a) our placement algorithm with a Scalable Force Directed Placement (SFDP) eliminates transition crossings; (b) SFDP alone results in multiple crossings; and (c) the Frucheterman-Reingold (FR) algorithm has one crossing. For the 6-site K+ ion channel model: (d) our placement algorithm with SFDP creates an evenly spaced layout between nodes and maintains a hierarchical structure; (e) SFDP alone shows haphazard node placement and visible clustering; (f) FR results in a highly clustered layout. The clustering and complexity of transition cross overs in e and f severely obscure pathway connectivity.

Now that the graphs are loaded, we want to identify the dominant mechanistic pathways from their cycle-resolved net flux. To do this, we will set the flux % filter minimum to 2% and the direction filter to net (‘N’) (**Figure 5**). Now, utilizing the legend in the ‘Display’ tab, we can locate the specific rate- and flux-limiting steps for each cycle that met the criteria of the filters. Furthermore, all pertinent attributes specific to the filtered view of the system can be found in the dynamic data table for easy access to aid in analysis. Once a user has landed on a useful layout of their network, they can save the current graph view using the ‘File’ tab. If a user wants to continue their work later, saving in the .gt file format encodes the entire current state of the program and can be reloaded at any later date.

**Figure 5:**
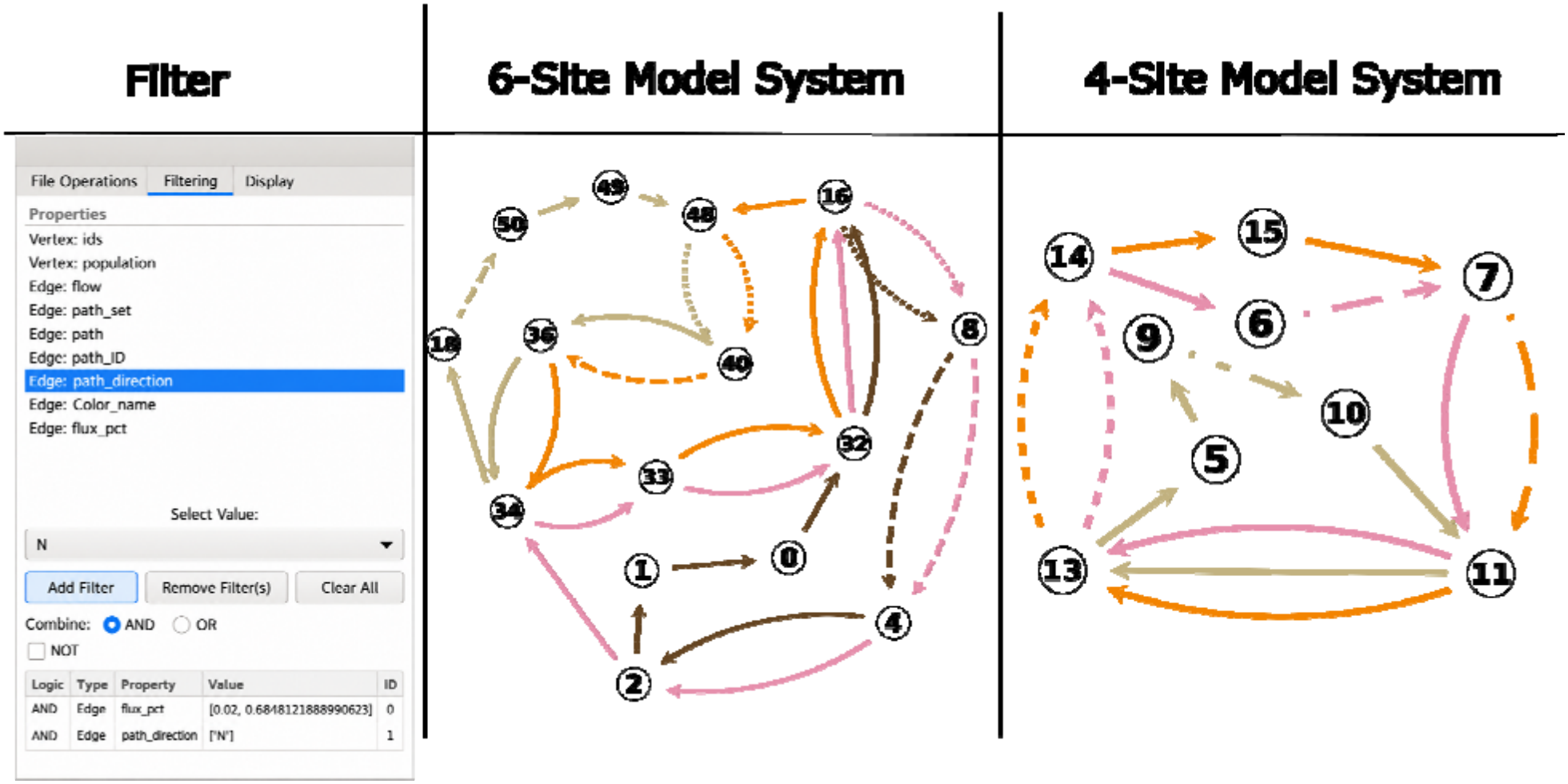
Filtered 6-site and 4-site model graph networks. The filter tab (left) enables the user to dynamically show and hide pathways that fit different attributes and lists currently applied filter settings.

### 3.2 Comparison of Cycle Decompositions Under Varying External Conditions

We now want to compare flux through the 4-site model ion-channel under different voltages (-100 mV and -50 mV) to understand how the dominant flux pathways respond to different driving forces. Using the cyclic flow decomposition output for each condition, we can load the first solution (pathways with quantified fluxes) and manually adjust the node placement if needed. We then select ‘Apply Existing Graph Position’ and load in the second solution, making use of the fact that both systems share the same nodes. Once both networks are set up, we can set the minimum flux to 5% and the direction to ‘N’ for net to obtain the view of the dominant net flux pathways in both conditions (**Figure 6**).

**Figure 6:**
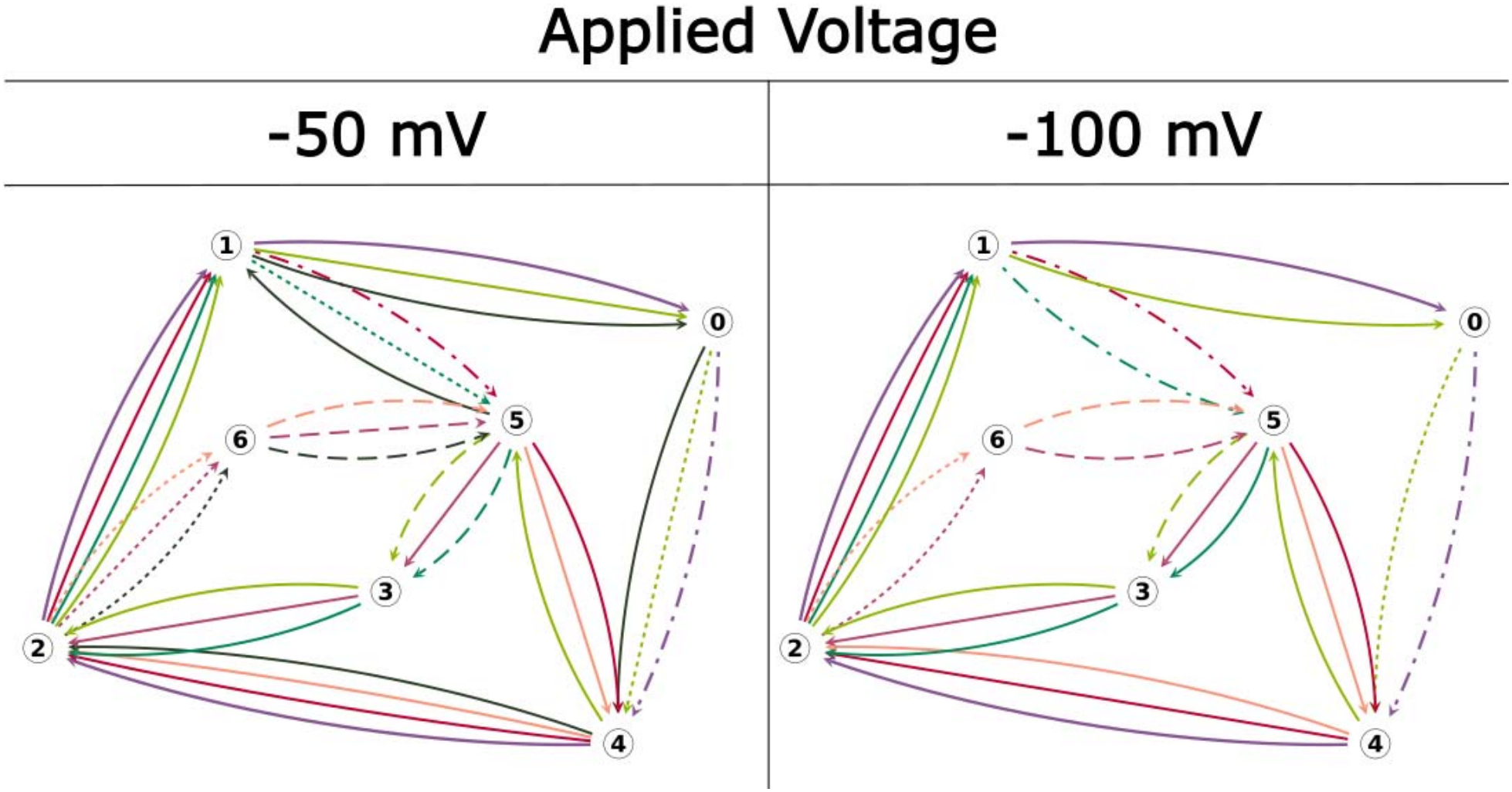
Ion permeation through model K^+^ ion channel driven by different voltages. nCORE retains the layout making it easy to visualize changing flux pathways (e.g., black is not present at -100 mV) and pathway attributes (e.g., green has a separate rate limiting step (RLS, 5→3) and flux limiting step (FLS, 1→5) at -50 mV but the same RLS and FLS (1→5) at - 100mV).

It becomes apparent that the dark green cycle, 1-5-3-2-1, swaps from having its rate- and flux-limiting steps on different transitions (dashed and dotted arrows, respectively) under -50 mV to having them on the same transition (dash-dotted arrow) under -100 mV. There is also the appearance of the (black, 0-4-2-6-5-1-0) that meets the flux criteria under -50 mV but does not under -100 mV. These changes in dominant cycles demonstrate that the operative transport mechanism shifts with the applied voltage. nCORE makes this mechanistic redistribution directly visible by preserving the network layout and attributes while displaying changes in cycle-specific flux and limiting transitions. These features provide a streamlined workflow for exploring and comparing highly interconnected networks.

## 4. Impact

The central contribution of nCORE is a visualization framework that places complete mechanistic pathways, rather than individual nodes and edges, at the center of network visualization and analysis. By preserving pathway identity even when pathways share states and transitions, nCORE allows users to identify which pathways carry flux and where they diverge, converge, or overlap. Consistent node placement further enables direct comparison of networks under different conditions, highlighting changes in flux distribution among competing pathways without obscuring the underlying mechanistic differences through changes in graphical layout. Together, the cycle-first layout, pathway-specific attributes, and conditional filtering provide a systematic approach to visualizing and comparing complex, interconnected mechanistic networks.

The framework accommodates closed, open, and hybrid networks. Cyclic pathways retain their identities and attributes, while designated source and sink states allow the representation of pathways connecting network inputs and outputs. These capabilities are applicable to systems involving both cyclic and noncyclic mechanisms, including molecular machines, transporters, heterogeneous catalysis, chemical reaction networks, metabolic systems, and cell signaling. In each case, pathway-resolved representations provide a means of examining how individual mechanistic pathways contribute to collective network behavior, analogous to how individual molecules contribute to ensemble behavior.

Early versions of nCORE have been applied to pathway-resolved analysis of ion-channel mechanisms and used to generate network representations in previous publications and presentations [11, 13, 14]. Similar analyses may be informative for other systems involving interconnected intermediate states. For example, the YME1 ATPase can be represented as a network of competing mechanistic cycles associated with substrate translocation. Given an appropriate kinetic model, pathway-resolved visualization could facilitate comparisons of proposed translocation mechanisms and their relative contributions under different conditions [15-18]. Such applications illustrate the potential utility of the framework for examining mechanistic heterogeneity in complex kinetic networks.

## 5. Conclusions

nCORE provides a pathway-oriented framework for visualizing and comparing mechanistic networks using decomposed pathways and their associated attributes. Its cycle-first layout preserves the identities, directions, shared transitions, and pathway-specific properties of overlapping cyclic mechanisms, while designated source and sink states extend the framework to open and hybrid networks. Interactive filtering and consistent node placement support the examination of individual pathways and comparisons across different network conditions.

Application to model ion-channel networks demonstrates the ability to distinguish competing permeation pathways, display their associated limiting transitions, and visualize voltage-dependent changes in the distribution of flux. These examples illustrate how pathway-oriented visualization supports the interpretation of interconnected kinetic networks and suggest its applicability to other biological and chemical systems in which multiple pathways contribute to overall network behavior.

## Acknowledgements

The authors gratefully acknowledge the feedback of Hannah Weckel-Dahman, Alex Daum, Orion Harmon, and Ryan Carlsen. This work was supported by the NIH NIGMS (R35GM143117) and the computational resources provided by the Center for High-Performance Computing (CHPC) at the University of Utah.

